# Verifying more is not enough when false positives strongly track the environmental gradient in occupancy models

**DOI:** 10.64898/2026.12.11.773427

**Authors:** Diogo B. Provete, Tessa Rhinehart, Liliana Piatti, Larissa S. M. Sugai

## Abstract

1. Automated classifiers make passive acoustic monitoring feasible at scale, but the thresholds that turn their confidence scores into detections introduce false positives. Occupancy models that combine classifier detections with recordings verified at a subset of sites can estimate the false-positive rate, but few acoustic studies use them, and most assume one rate for all sites. When false positives follow the environmental gradient of interest, it is unclear whether verification allows valid inference on its relationship with occupancy.
2. Here, we simulated classifier data with homogeneous, random, and structured false-positive rates, varying how closely false positives tracked the occupancy covariate and the share of sites verified (0–90%). We compared Bayesian and maximum-likelihood false-positive occupancy models by the coverage and bias of the estimated relationship between occupancy and the gradient. We also fitted covariate-dependent false-positive rates, simulated an observation-confirmation design, and analysed acoustic data on the Common Pauraque.
3. A constant-rate model returned calibrated intervals for the environmental relationship when false positives were homogeneous or weakly tied to the gradient. However, when false positives strongly tracked the gradient, it attenuated or reversed this relationship, with narrow intervals rarely containing the true value; verifying more sites did not improve it. Under observation confirmation, it removed half or more of the bias of ignoring false positives but still missed the true value under strong confusion. Modelling the false-positive rate on the confusing gradient restored calibration; modelling it on the occupancy covariate recovered part of it, at almost no cost under homogeneous false positives. A covariate-free site random effect on the rate recovered more than the occupancy covariate, but not the full calibration. Cross-validation detected strong structured confusion. In the nightjar data, false positives rising with temperature at a low threshold seem to explain part of a sign change in the temperature relationship.
4. When false positives follow an environmental gradient, modelling them with the occupancy covariates and any measured correlate of the confusion seems more useful than verifying more recordings under a constant rate. Verified recordings should be drawn at random and the design checked by simulation, implemented in the R package `crywolf`.

## Introduction

Passive acoustic monitoring has become one of the main approaches to survey vocal animals over large areas and long periods. Because autonomous recorders collect far more audio than any team of observers could listen to (Gibb et al. 2019, Sugai et al. 2019), automated classifiers, such as the convolutional neural network BirdNET (Kahl et al. 2021), are needed to predict species presence in passive recordings. These classifiers return a confidence score for short segments of audio (e.g., 3-s segments), which are usually turned into detections by setting a threshold (Knight et al. 2017, Wood and Kahl 2024). However, a threshold low enough to keep a useful fraction of the true positives, i.e., the segments that contain the target species, usually also retains false positives, the segments that do not contain it. Classifiers with no or negligible false positives exist (e.g., Larkin et al. 2024), but they generally require purpose-built models fine-tuned on the data to which they are applied. As a result, false positives are an inherent property of most thresholded acoustic datasets, and their consequences for ecological inference deserve closer attention.

Site-occupancy models separate the probability that a species occupies a site from the probability of detecting it when present (MacKenzie et al. 2002). However, they treat every detection as genuine in their standard form, and even low rates of false positives may inflate estimated occupancy (Royle and Link 2006). Yet only 15 of 188 studies that combined acoustic detection with occupancy models used a false-positive occupancy model (Martins et al. 2025). Miller et al. (2011) showed that this bias can be corrected by combining an uncertain detection method (e.g., scat or tracks) with a certain one (e.g., a visual encounter) that unambiguously confirms occupancy at some sites. Chambert et al. (2015) named this the site-confirmation design, and distinguished it from the observation-confirmation design, in which a subset of the ambiguous observations themselves is later confirmed or rejected with a second method. Both designs suit acoustic surveys. In the site confirmation, a listener annotates recordings drawn independently of the classifier, so that the verified data confirm occupancy without labelling any automated detection as true or false, whereas in an observation confirmation, the listener reviews a subsample of the automated detections and labels each of them (Chambert et al. 2018). More recent models also use the classifier scores themselves (Rhinehart et al. 2022, Ogawa et al. 2025) or account for detection heterogeneity (Clement et al. 2022), and models that let the false-positive rate vary among sites and surveys are available (Ferguson et al. 2015). Nonetheless, empirical applications have estimated a single rate for all sites (e.g., Clement et al. 2014). Therefore, whether the correction ensures reliable inference on environmental relationships seems to depend on how false positives are distributed among sites, and not only on how many of them there are.

There are good reasons to expect that false positives are not distributed at random. Classifier false positives tend to be misidentifications of sounds that resemble those of the target species, and species with similar vocalizations are harder for BirdNET to distinguish (Funosas et al. 2024). False detections may also concentrate where or when the target is unlikely to occur (Petry et al. 2026), and the sources of confusing sounds, such as acoustically similar species or particular kinds of background noise, may themselves be associated with habitat. Stolen et al. (2019) showed that the false-positive rate can vary among sites enough to bias occupancy, unless that variation is modelled. In contrast, in simulations of abundance and arrival-time estimators, Clare et al. (2021) found that models following the observation-confirmation design reduced bias substantially even when few detections were confirmed or the false-positive process was misspecified, and that site-confirmation models were nearly unbiased once enough detections were confirmed. Interestingly, the choice of classifier threshold changed the estimated relationships between environmental covariates and the nightly vocal activity of a Neotropical nightjar (Piatti et al. 2026), which suggests that the detections a threshold lets in were associated with those covariates. However, it remains unclear how strongly false positives must track a covariate before the robustness reported by Clare et al. (2021) breaks down for the environmental relationship in single-season occupancy, at the verification effort that monitoring programs can realistically afford, and whether verifying more sites or modelling the false-positive process can then restore calibrated intervals. We therefore focus on the case that seems most detrimental to ecological inference, in which the false-positive rate tracks the same environmental gradient whose relationship with occupancy is being estimated.

Here, we used a simulation study to evaluate a novel Bayesian false-positive occupancy model for the site-confirmation design, together with the maximum-likelihood estimator `occuFP` of the R package `unmarked` (Fiske and Chandler 2011). We simulated three scenarios, in which the false-positive rate was homogeneous, varied among sites at random, or rose along the occupancy covariate. Specifically, we asked (i) how the coverage and bias of the environmental effect respond to each scenario; (ii) whether verifying more sites restores calibration under structured confusion; (iii) whether modelling the false-positive rate on a covariate restores it, and which covariate a user would need; and (iv) how strongly false positives must track the gradient before the constant-rate correction fails. We expected a constant false-positive rate to remain calibrated for the environmental effect under homogeneous and unstructured false positives, as random variation among sites is not aligned with the covariate. Conversely, we expected it to attenuate that effect under structured confusion, as part of the false detections would be attributed to occupancy. We also followed up on the results of Clare et al. (2021) with two further experiments, one that varied the strength of the confusion and its correlation with the occupancy covariate, and one under the observation-confirmation design that they used. We also illustrate the problem with acoustic data on a Neotropical nightjar (Piatti et al. 2026). The models are available in the new R package `crywolf`.

## Material and Methods

### Overview of the simulation experiments

We ran five simulation experiments, each addressing one question (Table 1). The main experiment asked whether the constant-rate model stays calibrated when false positives are homogeneous, vary among sites at random, or rise along a gradient correlated with the occupancy covariate, and whether verifying recordings at more sites restores the environmental effect in the last case. The covariate experiment asked whether modelling the false-positive rate on a site-level covariate restores the environmental effect, and how much this depends on the covariate chosen. The intensity experiment asked how strong the confusion must be, and how closely the confusing gradient must track the occupancy covariate, before the constant-rate model fails. The checks experiment asked whether modelling the false-positive rate on the occupancy covariate widens the intervals when false positives are in fact homogeneous, and whether cross-validation and posterior predictive checks can detect from the data that the false-positive rate tracks that covariate. It also asked whether a site random effect on the false-positive rate, which needs no covariate, recovers the environmental effect under structured confusion. The observation-confirmation experiment asked whether the failure under structured confusion also occurs when individual automated occasions, rather than separate recordings at a subset of sites, are checked. We used site confirmation throughout because it was the design of the study, in which recordings are drawn at random for verification independently of the classifier output. The observation-confirmation experiment asks whether the failure depends on the design, not which design is preferable, a comparison that would require matching the verification effort of the two designs. Finally, we applied the site-confirmation model to passive acoustic monitoring data on a nightjar.

**Table 1.** Design of the simulation experiments. Each condition has 100 replicates, except the ten structured-confusion conditions of the main design, which have 300. In scenario II, the site-level false-positive rates were drawn from a Beta distribution with concentration 2. Verification is the share of sites with three verified occasions each or, under observation confirmation, the share of automated occasions checked. Constant, constant false-positive rate; W, the covariate of the false-positive rate in the fitted model (*w*, the confusing gradient; *x*, the occupancy covariate). The rows of the checks experiment were refitted with `crywolf` on the first 100 datasets of the main design and compared by leave-one-site-out cross-validation and posterior predictive checks (PPC).

| **Experiment** | **Scenario** | **p<sub>10</sub>** | **Verification** | **γFP; cor(w, x)** | **Models fitted** | **Conditions** |
|---|---|---|---|---|---|---|
| Main | I | 0.01; 0.05; 0.20 | 0–50% of sites | – | Constant (Stan, occuFP) | 9 |
|  | II | 0.05; 0.20 | 10%, 30% of sites | – | Constant (Stan, occuFP) | 4 |
|  | III | 0.05; 0.20 | 10–90% of sites | 1.5; 0.7 | Constant (Stan, occuFP) | 10 |
| Covariate p<sub>10</sub> | III | as above | as above | as above | W = w and W = proxy of w (Stan, paired with the main design); W = x (Stan, occuFP, new datasets) | 10 |
|  | III | 0.05; 0.20 | 30% of sites | 1.5; 1.0 | Constant and W = x (Stan, occuFP) | 2 |
| Intensity | III | 0.05 | 30% of sites | 0.25–1.5; 0.3, 0.7, 1.0 | Constant (Stan, occuFP) | 12 |
| Checks | I | 0.01; 0.05; 0.20 | 0–50% of sites | – | Constant and W = x | 9 |
|  | II | 0.05; 0.20 | 10%, 30% of sites | – | Constant and site random effect on p<sub>10</sub> | 4 |
|  | III | as above | as above | 1.5; 0.7 | Constant, W = x, and site random effect on p<sub>10</sub> | 4 |
| Observation confirmation | I | 0.05; 0.20 | 10% of occasions | – | Constant and W = x | 2 |
|  | III | as above | 5%, 10%, 30% of occasions | 0.5, 1.0, 1.5; 0.7 | Constant and W = x; W = w at γFP = 1.5 | 18 |
|  | III | as above | as above | 0.5, 1.0, 1.5; 1.0 | Constant and W = x; occupancy model that ignores false positives (unmarked) | 18 |

### The false-positive occupancy models

We assessed the performance of a Bayesian false-positive occupancy model (Figure 1) fitted to simulated acoustic data and to an empirical dataset. We used the multiple-methods variant of the site-confirmation design (Chambert et al. 2015), a development of Miller et al. (2011) that estimates occupancy from the detections of two observation processes. The occupancy probability ψ_i_ of each unit *i* follows:

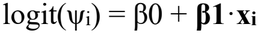

where **x_i_** is the vector of occupancy covariates (e.g., environmental gradients) and **β1** is the vector of coefficients that describe the relationship of each covariate with occupancy. The unit is the site in the simulations and the site-night in the empirical example. Here, we use the term *occupancy* in the context of passive acoustic monitoring (Nichols et al. 2008), following Amundson et al. (2014). The ecological process places each unit *i* in a latent state *z_i_*, occupied (z_i_ = 1) or not (z_i_ = 0), as follows:

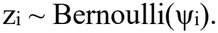

**Figure 1.**
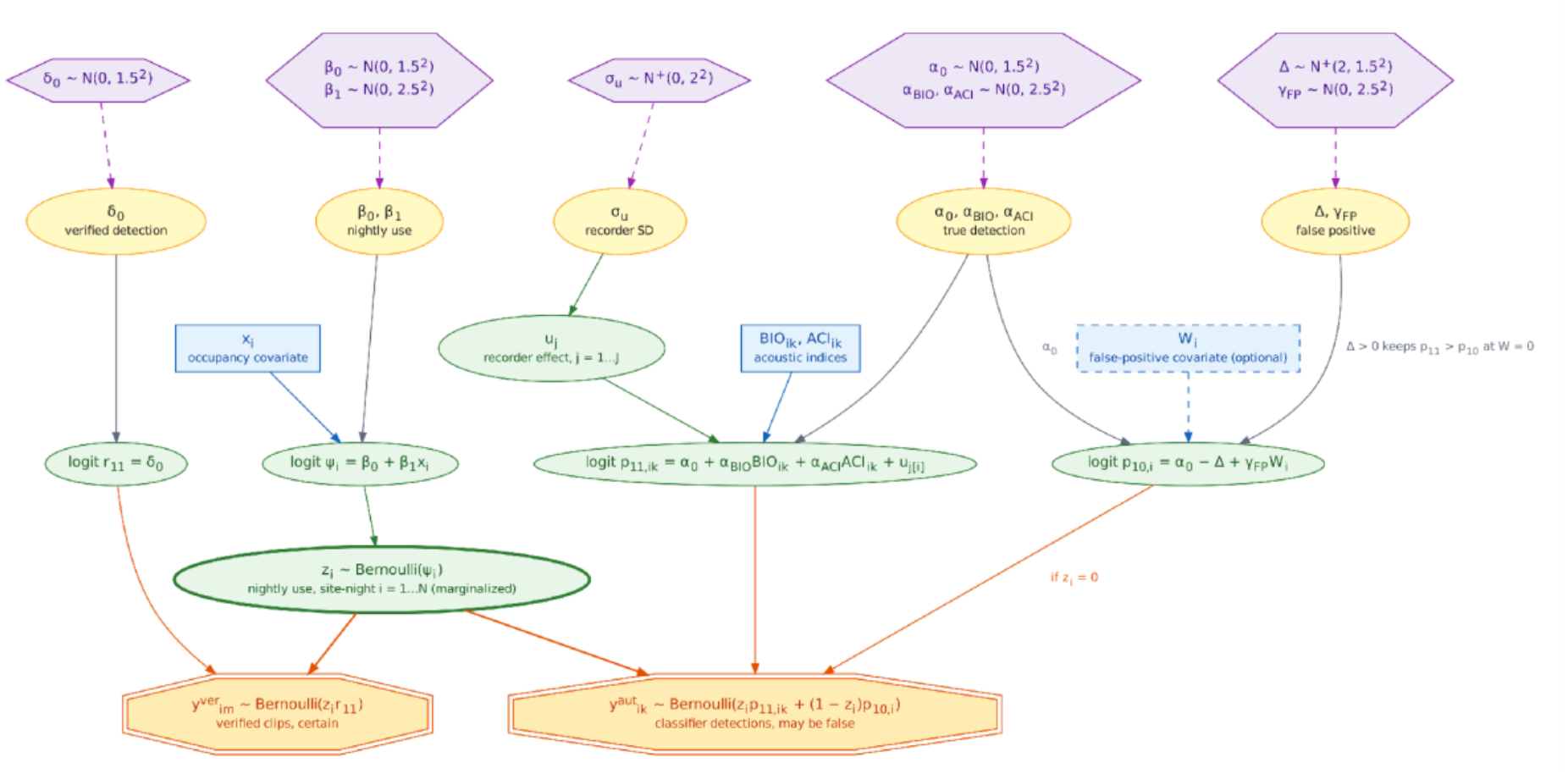
Directed acyclic graph of the false-positive occupancy model as implemented in Stan. Purple hexagons are priors, yellow ellipses are parameters, blue boxes are observed covariates, green ellipses are latent quantities and linear predictors, and orange double octagons are the two observation processes. Notice that the false-positive rate shares the intercept α0 with the true-positive rate and sits below it by the positive gap Δ, which resolves label switching, and that the dashed false-positive covariate W_i_ is optional: with γFP = 0 the model reduces to the constant-rate one. The latent state z_i_ is marginalized in the likelihood, and the verified clips, being certain, anchor the false-positive rate.

### Site-confirmation design

The detection process at each unit combines a verified process, the manual review of recordings by a listener, with an automated, unverified process, the classifier applied to the passive recordings. We assume that the verified process is certain, so that a verified detection proves occupancy and carries no false positives. The automated process may register the species whether or not the unit is occupied. An automated occasion *j* at unit *i* yields a detection y_ij_ with the true-positive probability p_11_ if the unit is occupied, and with the false-positive probability p_10_ if it is not:

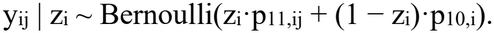

A verified occasion *k*, available only at the verified units, yields a detection v_ik_ with probability r_11_ if the unit is occupied and never if it is not:

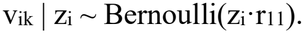

Because no verified detection arises at an unoccupied unit, the verified process anchors p_10_. The listener annotates recordings drawn independently of the classifier output and does not label automated detections as true or false. This is the defining property of site confirmation in Chambert et al. (2015), and the reason why the parameter *b* of their multiple-detection-states variant does not appear in our model. Both p_11_ and p_10_ are modelled on the logit scale, with the covariates described below.

### Observation-confirmation design

In the observation-confirmation design (Chambert et al. 2015), a listener checks every observation in a random subset of automated occasions and records whether the occasion held only false observations, only true ones, both, or none. False observations can then occur at occupied units too. Let s_1_ be the probability that an occasion holds at least one true observation of the species, and s_0_ the probability that it holds at least one false one. An unchecked automated occasion then yields a detection with probability p_11_ = 1 − (1 − s_1_)(1 − s_0_) at an occupied unit and p_10_ = s_0_ at an unoccupied one. A checked occasion *k* yields a true observation t_ik_ and a false observation f_ik_, with

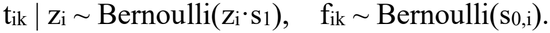

Because the checked occasions identify s_0_ directly, this design needs no verified units. We modelled s_1_ and s_0_ on the logit scale, as p_11_ and p_10_ in the site-confirmation design.

### Models of the false-positive rate

In both designs, we fitted alternative models of the false-positive rate (Table 1). The constant-rate model assumes the same rate at every unit, logit(p_10_) = α0 − Δ, where α0 is the intercept of logit(p_11_) and Δ > 0 is the gap described under Model fitting. The covariate model lets the rate vary among units along a site-level covariate W_i_,

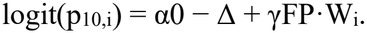

We write W, not *w*, for the covariate given to the model. When γFP = 0, the model reduces to the constant-rate one. We used three choices of W. First, we used the confusing gradient itself (W = *w*) as a positive control, in which γFP has a known true value of 1.5. Second, we used the occupancy covariate (W = *x*), a choice we call the “practical fix,” as it simulates a case where *x* is the only candidate variable a user actually measures. Third, we used a noisy proxy of the confusing gradient, W = 0.7w + 0.71ε, with ε independent of *x*, which stands for a measured correlate of whatever confounds the classifier. The site random-effect model lets the rate vary among units at random, logit(p_10,i_) = α0 − Δ + e_i_, with e_i_ ∼ Normal(0, σFP). As a reference in the observation-confirmation experiment, we also fitted a standard occupancy model that ignores false positives, with the R package `unmarked`.

A model in which the false-positive rate varies along the gradient could outperform the constant-rate model either because the constant rate is a wrong assumption, or because the multiple-methods correction itself cannot cope with a rate that varies along the gradient. The positive control separates the two. If the covariate model given W = *w* recovers the environmental effect on the same datasets, the failure of the constant-rate model comes from the assumption of a constant rate, not from the correction.

We modelled detection with different covariates in the simulations and in the empirical example. In the simulations, true detection was constant (p_11_ = 0.6), and the simulated data had no recorder effect. The Bayesian model nonetheless estimated slopes of p_11_ on two simulated acoustic covariates whose true values were zero, so that it had the same structure as in the empirical example, whereas `occuFP` modelled p_11_ as a constant. Neither framework included a recorder effect in the simulations, both because the data had none and `occuFP` cannot fit random effects. In the empirical example, we modelled p_11_ on two acoustic indices that describe the acoustic conditions of each recording, the Bioacoustic Index (BIO; Boelman et al. 2007) and the Acoustic Complexity Index (ACI; Pieretti et al. 2011), with a random intercept for each recorder, and p_10_ as a constant.

### Model fitting

We fitted the model by Hamiltonian Monte Carlo (HMC) in Stan (Carpenter et al. 2017), through cmdstanr v. 0.9.0.9002 (Gabry and Češnovar 2023) and CmdStan v. 2.39–2.40 in R v. 4.6.1 (R Core Team 2024). Because HMC cannot sample discrete parameters, we summed the latent state z_i_ out of the likelihood, which is the usual way of fitting occupancy models in Stan, and the resulting likelihood is the one maximized by `occuFP`. False-positive models are prone to label switching, in which p_11_ and p_10_ exchange their roles between two equally likely solutions (Royle and Link 2006). To prevent it, we constrained the true-positive rate to exceed the false-positive rate through a positive gap Δ, so that logit(p_10_) = α0 − Δ, where α0 is the intercept of logit(p_11_). We used weakly informative priors, Normal(0, 1.5) on the intercepts, Normal(0, 2.5) on the slopes, including γFP, Normal(2, 1.5) truncated at zero on the gap and half-Normal(0, 2) on the standard deviation of the recorder effect and half-Normal(0, 1) on σFP, and checked them by prior predictive simulation, that is, by simulating data from the priors alone before fitting. Unless stated otherwise, all fits used four chains with 1,000 warm-up and 1,000 sampling iterations, with a target acceptance rate of 0.95. We assessed convergence with the potential scale reduction factor (*R̂* ≤ 1.01), the effective sample size (ESS) and the number of divergent transitions.

We created Bayesian implementations of both the site-confirmation design and observation-confirmation design occupancy models in the R package `crywolf`, which uses Stan through `cmdstanr`. The package takes one formula for each of the four processes (occupancy, verified detection rate, false-positive detection rate, and true-positive detection rate) and fits both designs. It also provides leave-one-site-out cross-validation, posterior predictive checks, and simulations for the design of a survey (Supplementary Material). In addition, it reads the verified recordings and their sampling design exported by the R package `sheepdog` (*in review*), which selects the recordings to be verified from BirdNET outputs. In seven designs of the main simulation, the log densities of `crywolf` and of the Stan programs of the Zenodo repository agreed to within 2 × 10⁻¹² at every posterior draw, so we ran the additional checks described below with `crywolf`.

### Data simulation

We simulated datasets under the 23 combinations of false-positive scenario, false-positive rate, and share of sites verified (hereafter, conditions) described below (Table 1). Each dataset had 300 sites with 20 automated occasions per site, and each verified site contributed three verified occasions (Table 1). The value of the occupancy covariate *x_i_* at each site *i* was drawn from a Normal distribution and standardized. We simulated true occupancy Z_i_ at each site using a draw from a Bernoulli distribution

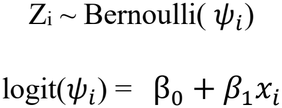

with β_0_ = 0 (occupancy of 0.5 at the mean of *x*) and an environmental effect β_1_ = −0.8.

We created a simulated encounter history for each site by combining true detections with false-positive detections. We simulated true detections at occupied sites with a probability p_11_ = 0.6. We simulated false-positive detections at occupied or unoccupied sites according to each of three false-positive scenarios: (i) homogeneous false-positive rate at all sites, the assumption of the model; (ii) unstructured false-positive rates, with site-level rates drawn from a Beta distribution independently of the occupancy covariate *x*; and (iii) structured false-positive rates, in which the site-level rate increases along the environmental gradient *w* correlated with *x*, as it would when an acoustically similar species has similar, but not identical, habitat preferences to the target species (Stolen et al. 2019). Under structured confusion, *w* was a standardized gradient with cor(w, x) = 0.7, and the site-level rate followed

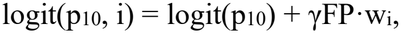

with γFP = 1.5, so that p_10_ is the rate at the mean of *w* (Figure S1). We call γFP the confusion strength. We crossed the three scenarios with two false-positive rates (0.05 and 0.20) and two levels of verification (10% and 30% of sites). We also added two homogeneous conditions with a near-zero rate (0.01), at 10% and 30% of sites verified, and a homogeneous sweep of verification (0%, 5%, and 50% of sites) at a rate of 0.05. To test whether verifying more restores the environmental effect, we added a structured confusion sweep from 10% to 90% of sites at both rates. This gave 23 conditions, with 100 replicates each, and 300 for the ten structured confusion conditions (Table 1).

For the covariate experiment, the positive control and the proxy were fitted to the first 100 datasets of each structured-confusion condition, regenerated from their stored seeds, so that their comparisons with the constant-rate model are paired on identical data. The practical fix was fitted to 100 new datasets per condition and compared with the constant-rate fits of the main experiment. It was also fitted, together with the constant-rate model, to two conditions at 30% of sites verified in which false positives depend on the occupancy covariate exactly (*w* = *x*).

For the intensity experiment, we crossed four values of γFP (0.25, 0.5, 1.0, and 1.5) with three values of cor(w, x) (0.3, 0.7, and 1.0), at a false-positive rate of 0.05 with 30% of sites verified, and fitted the constant-rate model in both frameworks to 100 datasets per condition. At cor(w, x) = 1.0, false positives depend on the occupancy covariate itself. A larger γFP also raises the marginal false-positive rate, from 0.051 to 0.100.

For the observation-confirmation experiment, we kept the design of the main experiment and crossed γFP of 0.5, 1.0 and 1.5 with cor(w, x) of 0.7 and 1.0, at false-positive rates of 0.05 and 0.20. We checked 5%, 10%, or 30% of the automated occasions, that is, about 300 to 1,800 of the 6,000 occasions of a dataset. For comparison, verifying 30% of sites yields about 270 verified occasions. In every condition, we fitted the constant-rate model and the practical fix, and at cor(w, x) = 1.0 also the occupancy model that ignores false positives. This gave 8,200 Bayesian fits in 38 conditions of 100 datasets each (Table S2).

### Model evaluation

On each simulated dataset, we fitted two implementations of the site-confirmation false-positive occupancy model, the Bayesian model, and the maximum-likelihood estimator `occuFP` of the R package `unmarked` v. 1.5.2 (Fiske and Chandler 2011).

To evaluate the models, we scored the coverage of their 95% intervals, i.e., the fraction of replicates whose interval contains the true value (Morris et al. 2019). These were the equal-tailed credible interval for the Bayesian model and the Wald confidence interval for `occuFP` (Figure 2). A calibrated procedure returns a coverage near 0.95, and a lower coverage signals intervals that are too narrow. Following Williams et al. (2024) and Luijken et al. (2024), we report the Monte Carlo error of coverage and archive the code that reproduces every result (https://github.com/diogoprov/fpcalib). With 100 replicates, the Monte Carlo standard error of a coverage of 0.95 is 0.022, and 0.013 with 300. We also scored the bias and the root mean squared error (RMSE) of the point estimate, the posterior mean or the maximum likelihood estimate, and the mean width of the 95% interval.

**Figure 2.**
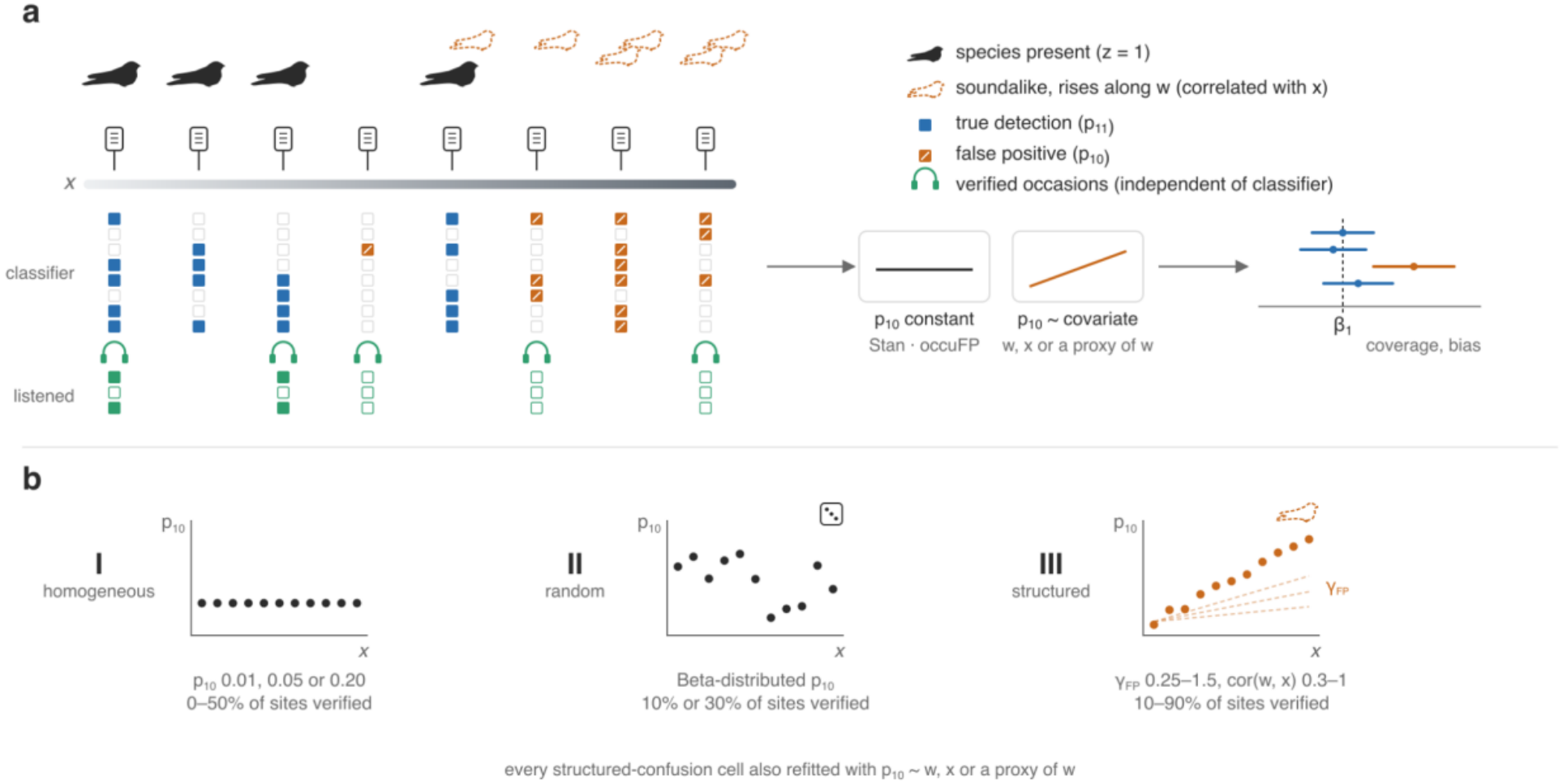
Design of the simulation study. (a) One replicate: sites lie along the occupancy covariate *x*, the target species occupies some of them (z = 1), and an acoustically similar species becomes commoner along a confusing gradient *w*, correlated with *x*, which raises the false-positive rate p_10_. A random subset of sites is verified by an expert. At each verified site, the expert listens to three occasions drawn independently of the classifier’s detections, so that verified records carry no false positives. Models with a constant or a covariate-dependent p_10_ are scored by the coverage and bias of the environmental effect β1. (b) The three false-positive scenarios and what was varied in each. Notice that in scenario III the effect of *w* on the logit of p_10_ (γFP) sets the strength of the confusion, and that the dashed lines stand for the weaker effects of the intensity block. Table 1 lists every condition and the models fitted to it. Silhouette of *Caprimulgus* by Ferran Sayol (PhyloPic, CC0).

In the checks experiment, we refitted with `crywolf` the first 100 datasets of 17 conditions of the main experiment, regenerated from their stored seeds, because these checks needed models and pointwise log-likelihoods that the main run did not produce. In the nine homogeneous conditions, we fitted the constant-rate model and the practical fix and compared the coverage and the mean width of their 95% intervals of the environmental effect, which shows whether the extra term widens the intervals when it is not needed. In these conditions and in the four structured-confusion conditions at 10% and 30% of sites verified, we also compared the two models by leave-one-site-out cross-validation (LOOCV), through the difference in Expected Log Predictive Density (ELPD), and took a difference above four units as a clear preference for one model (Sivula et al. 2025). If the data reveal that false positives track the occupancy covariate, cross-validation should prefer the practical fix in the structured conditions, but not in the homogeneous ones. We also compared the two models by a Posterior Predictive Check (PPC) of the detections per site. In the four unstructured conditions, we fitted the constant-rate model and the site random-effect model (Table S3, Fig. S1, Table S5). We also fitted the site random-effect model to the four structured-confusion conditions, to test whether letting the false-positive rate vary among sites without a covariate recovers the environmental effect and compared it with the other two models by cross-validation and by the PPC. The site random-effect fits used 2,000 warm-up and 2,000 sampling iterations, because with 1,000 of each the R̂ of many fits exceeded 1.01.

### Empirical example: nightjar case study

To illustrate an empirical case of structured confusion, we reanalysed the passive acoustic monitoring data on the Common Pauraque (*Nyctidromus albicollis*) of Piatti et al. (2026). The data comprise 97,806 one-minute recordings made every 15 min between November 2023 and February 2025 at seven sites in the Pantanal and the adjacent Cerrado, in Mato Grosso do Sul, Brazil, over 1,753 site-nights. We treated the site-night as the occupancy unit, so that occupancy here is nightly use (*sensu* Amundson et al. 2014), and the recording as the occasion. A recording was included as a detection in the encounter history when that recording contained at least one sound snippet that reached the score threshold of the custom-trained classifier of Piatti et al. (2026). The verification process was a set of 1,199 recordings annotated by ear by a single observer and selected in two stages. First, 960 recordings, about 1% of those at each site, were drawn at random, and the species was present in 43 of them. Second, 239 recordings were added to increase the number of presences. These were chosen using the scores of a BirdNET run, and probably after listening, and the species was present in 214 of them. Because the second stage depended on the classifier scores and probably on the true state, we used only the random stage as verified data in the main analysis and refitted every model with all 1,199 recordings as a sensitivity analysis. We modelled nightly use on the nightly means of temperature and relative humidity and on the log of the illuminated fraction of the moon, true detection on two acoustic indices, with a random intercept for each recorder, and the false-positive rate as a constant. We fitted this model at score thresholds of 0.2, 0.4 (the threshold that maximized F1; Piatti et al. 2026), 0.6, and 0.8 with the function `fp_threshold_sweep()` of `crywolf`. After the estimates had changed at the lowest threshold, we refitted the thresholds of 0.2 and 0.4 post hoc with the false-positive rate modelled on temperature and relative humidity. These refits used the priors and sampler settings of the simulation.

## Results

When the false-positive rate is constant, the Bayesian and `occuFP` model implementations both had similarly well-calibrated coverage (Figure 3). Under homogeneous false positives, the 95% interval of the Bayesian model contained the true false-positive rate in 95% of replicates and the true environmental effect in 96%, with a bias of −0.03 for the environmental effect. The calibration of the `occuFP` estimator was similar, with coverage of 0.94 and 0.96, respectively, and a bias of −0.02.

**Figure 3.**
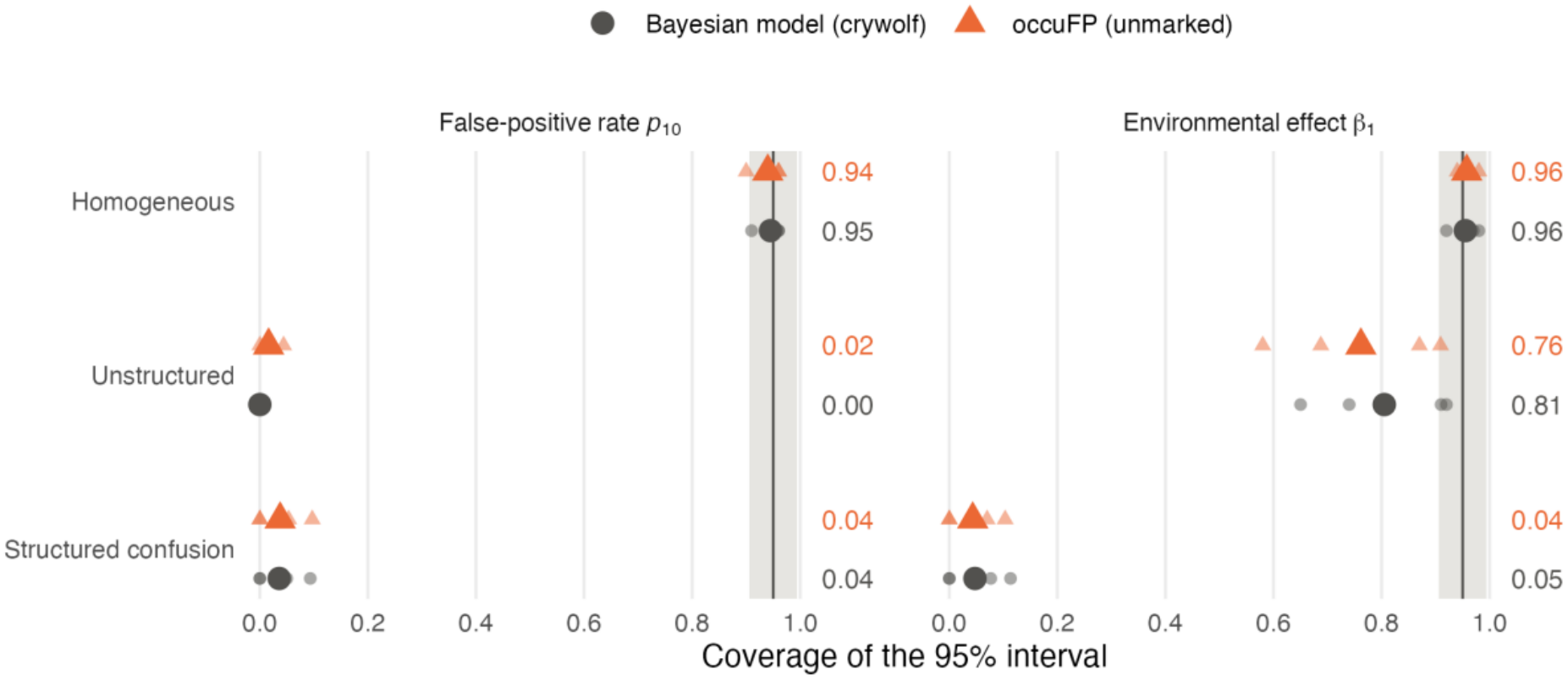
Interval coverage of the Bayesian false-positive model (dark grey circles) and the frequentist occuFP estimator (orange triangles), for the false-positive rate (left) and the environmental effect on nightly use (right), across the three false-positive scenarios. Each small symbol is one design condition, and the large symbol is the mean across conditions, given on the right of each panel. The vertical line marks the nominal 0.95, and the shaded band marks ±2 Monte Carlo standard errors for 100 replicates (0.91–0.99). Both frameworks are calibrated only when false positives are homogeneous.

Unstructured noise in the error rate of the classifier more strongly biased the estimate of the false positive rate, whereas the estimate of the environmental association was more robust, especially at lower false-positive rates. When the false-positive rate varied among sites at random, the coverage of the rate parameter itself fell to 0.00, as a single constant settled below the mean of the site-level rates (bias of −0.08; Figure 4a,b). Interestingly, the environmental association had a better coverage of 0.81 (0.91–0.92 at the lower and 0.65–0.74 at the higher false-positive rate) and a bias of +0.04 to +0.08 at the lower and +0.18 to +0.19 at the higher false-positive rate.

**Figure 4.**
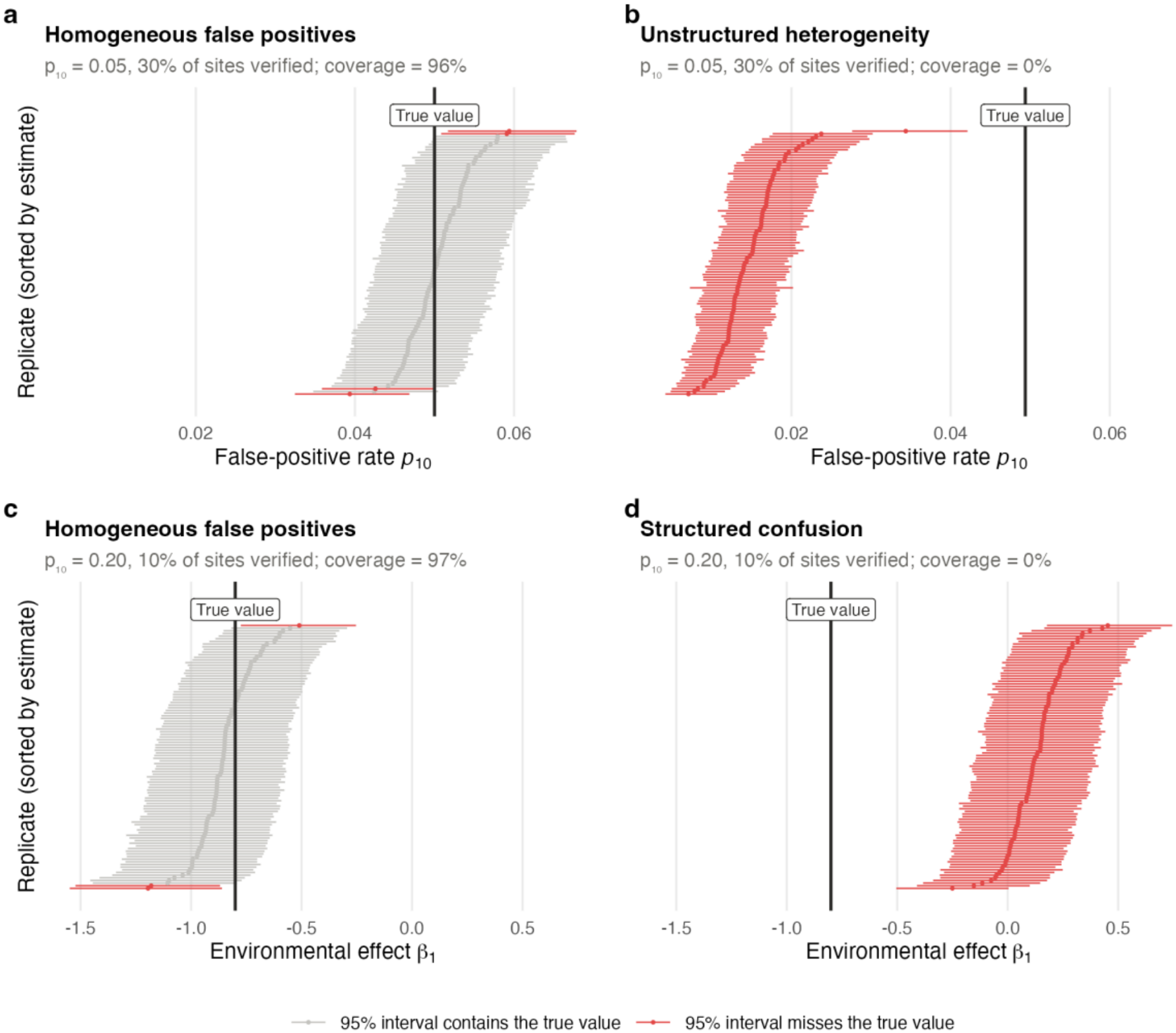
Posterior 95% credible intervals of the constant-rate Bayesian model in 100 replicates of one condition, under homogeneous false positives (a, c) and under heterogeneous false positives (b, d). (a, b) False-positive rate, at a true rate of 0.05 with 30% of sites verified, with unstructured heterogeneity in (b). (c, d) Environmental effect, at a true rate of 0.20 with 10% of sites verified, with structured confusion in (d). Intervals are ordered by their estimate and shown in grey when they contain the true value and in red when they miss it. The solid line marks the true value, which in (b) is the mean of the site-level rates. Notice that unstructured heterogeneity pulls the false-positive rate below its true mean with intervals as narrow as under the baseline, and that structured confusion moves the environmental effect from −0.8 to around zero, so that no interval contains the true value.

Under structured confusion, both the estimators of the false-positive rate and the environmental association exhibited poor coverage and large biases. The coverage of the false-positive rate fell to 0.04 and that of the environmental effect to 0.05. The bias of the environmental effect grew with the false-positive rate. At the lower rate it was +0.43, so that the true effect of −0.8 was estimated near −0.37. At the higher rate it reached +0.91, so that the mean estimate crossed zero to +0.11 (Figure 4c,d). However, this failure was not apparent from the intervals. The 95% interval of the environmental effect was slightly narrower than under homogeneous false positives (mean width 0.50–0.53, against 0.55–0.59), whereas the RMSE of its estimate rose from 0.14–0.17 to 0.40–0.92.

Interestingly, verifying recordings at more sites did little to improve the coverage and reduce the bias of the estimate of the environmental association (Figure 5). As verification rose from 10% to 90% of sites, its coverage increased from 0.08 to 0.20 at the lower false-positive rate and stayed at 0.00 at the higher one. The bias decreased slightly, but was still substantial, from +0.43 to +0.38 and from +0.91 to +0.82.

**Figure 5.**
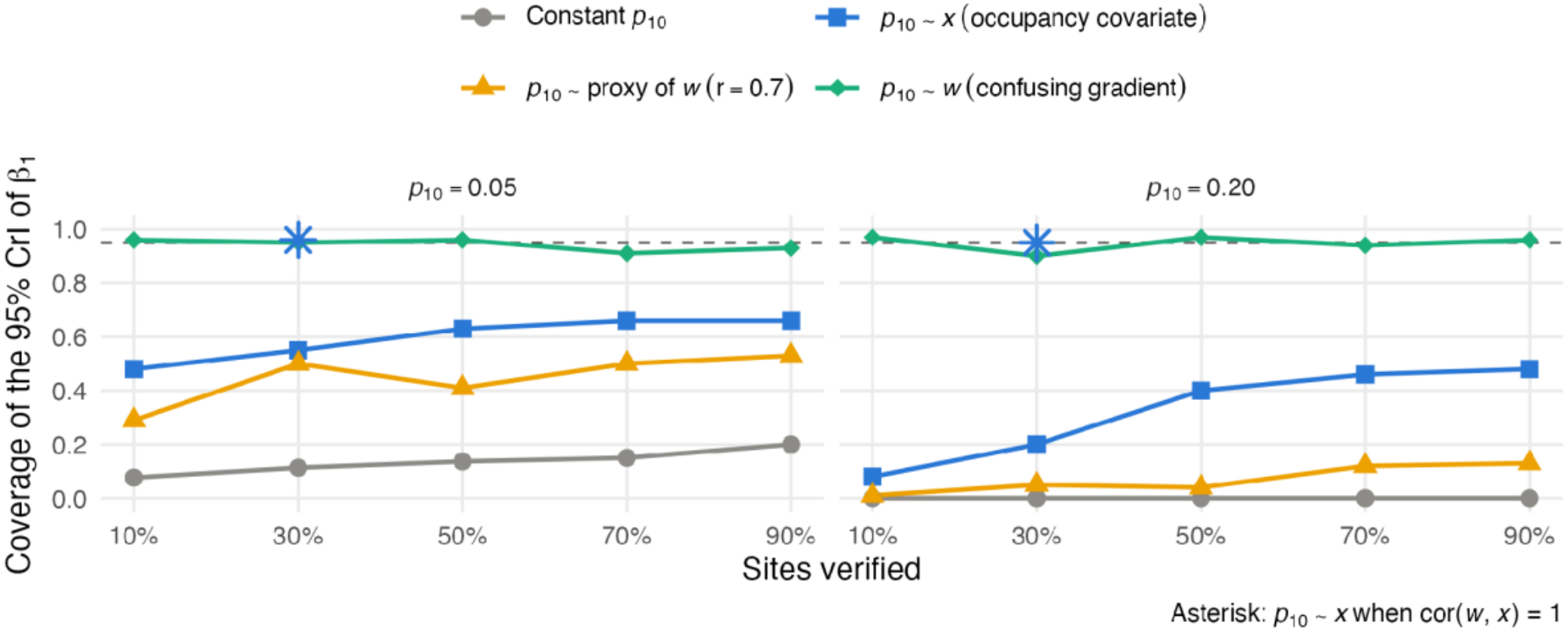
Coverage of the 95% credible interval of the environmental effect β1 against the share of sites verified under structured confusion, at the two false-positive rates (300 replicates per condition for the constant-rate model, 100 for the others); the dashed line marks the nominal 0.95. Notice that only the model given the confusing gradient *w* stays near 0.95 at every level of verification, that the occupancy covariate *x* recovers more than a proxy of *w* of equal correlation, and that both partial fixes improve with verification, while the constant-rate model barely does.

Conversely, modelling the false-positive rate using a site-level covariate enabled the model to accurately estimate the environmental effect and γFP (Figure 5). When the model included the confusion covariate (W = w), the estimator of the environmental effect had 90–97% coverage and a bias of −0.04 to +0.01 across the ten structured-confusion conditions, compared to 0.00–0.23 coverage and a bias of +0.37 to +0.93 for the constant-rate model fitted to the same datasets. It also recovered γFP, with mean estimates of 1.49–1.52 for a true value of 1.5 and coverage of 0.92– 0.98. The failure of the constant-rate model is therefore a consequence of misspecification, not of the multiple-methods correction.

In contrast, modelling the false-positive rate using correlates of the confusion covariate was a less effective solution. Given the occupancy covariate (W =*x*), coverage was 0.48–0.66 at the lower false-positive rate and 0.08–0.48 at the higher one, and the bias in the environmental covariate estimate fell by 34–62%. Unlike for the constant-rate model, coverage climbed as verification increased. When false positives depended on the occupancy covariate exactly (*w* = *x*), coverage was 0.96 and 0.95 at the two false-positive rates, against 0.01 and 0.00 for the constant-rate model. The `occuFP` estimator with the same covariate behaved in the same way (coverage of 0.44–0.63 and 0.07–0.46 at the two rates, and of 0.94 and 0.97 when *w* = *x*).

Modelling false-positive rate using a proxy of the confusion covariate recovered less, although it was as strongly correlated with the gradient (0.7) as the occupancy covariate was. Its coverage rose only to 0.29–0.53 and 0.01–0.13 at the two false-positive rates, and the bias in the environmental covariate estimate fell by 17–37%. Verifying more nonetheless reduced bias. At the higher false-positive rate, its bias fell from +0.77 with 10% of sites verified to +0.52 with 90%, whereas at these same levels of verification for the constant-rate model, bias changed only from +0.93 to +0.81.

The constant-rate model performed well at estimating the environmental association when false-positive rate had lower correlation with the environmental covariate (Figure 6). When the confusion was weak (γFP of 0.25 or 0.5), the 95% interval of the environmental effect contained the true value in 94–96% of replicates, with an absolute bias no larger than 0.012. This held at every correlation between the confusion gradient *w* and the occupancy covariate *x*, including when false positives depended on the occupancy covariate itself. However, the constant-rate model failed once γFP reached 1.0, and faster the more closely *w* tracked *x*. At γFP = 1.0, coverage fell from 0.92 to 0.76 and 0.63 as cor(*w*, *x*) rose from 0.3 to 0.7 and 1.0. At γFP = 1.5, it fell from 0.68 to 0.13 and 0.02, with the bias reaching +0.60. The `occuFP` estimator followed the same patterns, with coverage of 0.94–0.96 under weak confusion and of 0.02 at the strongest. Interestingly, the false-positive rate degraded earlier than the environmental effect. At γFP = 0.5 and cor(w, x) = 1.0, its coverage was already 0.50, against 0.95 for the environmental effect. The condition that repeats the main block with new datasets returned a coverage of 0.13 and a bias of +0.42, against 0.11 and +0.42 in the main run, within Monte Carlo error.

**Figure 6.**
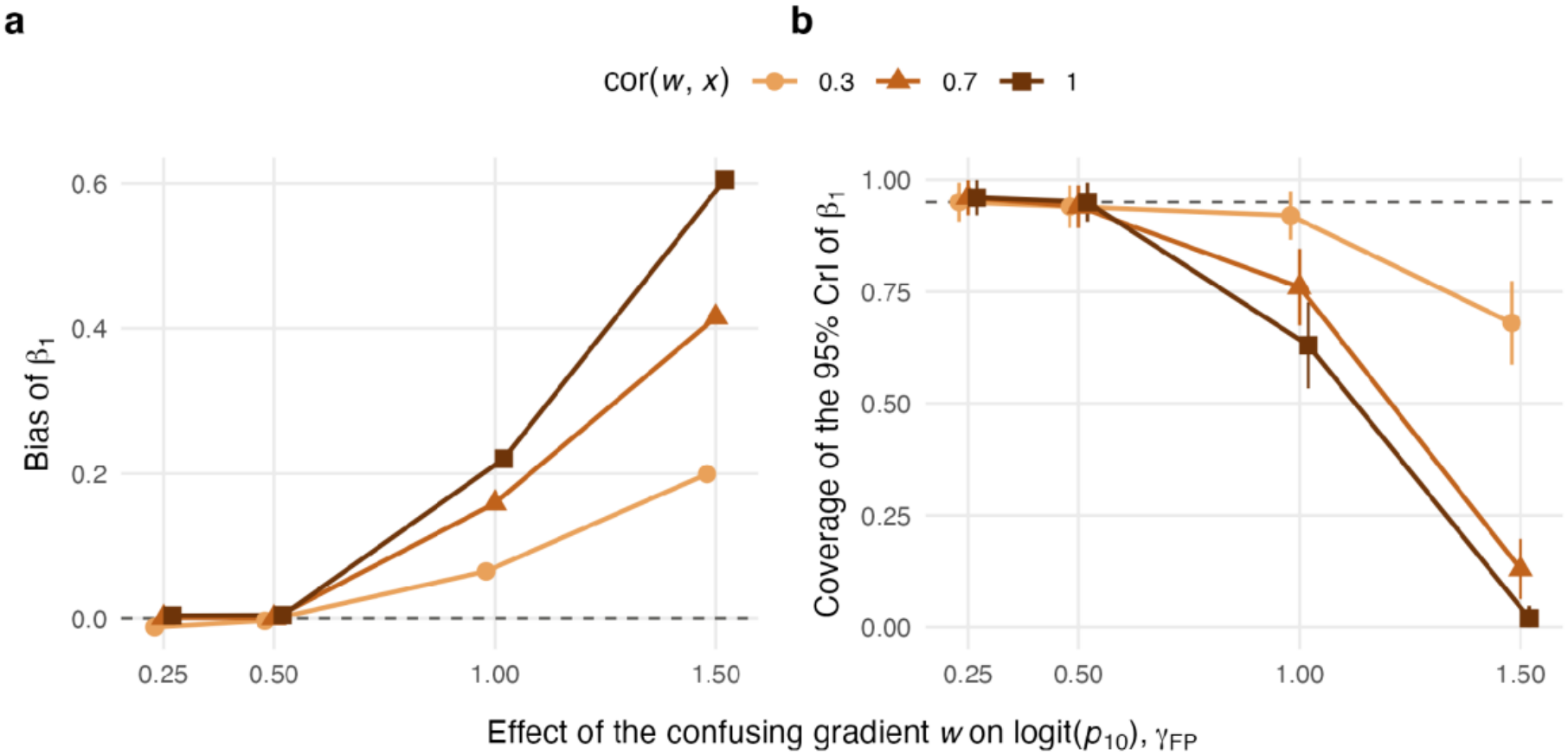
Bias and coverage of the 95% credible interval of the environmental effect under the constant-rate model as the confusion intensifies, at a false-positive rate of 0.05 with 30% of sites verified (100 replicates per condition). Notice that the correction holds for weak effects at every correlation, including when false positives depend on the occupancy covariate itself, and breaks down only when the effect is strong, and faster the more closely w tracks x.

The `occuFP` estimator was misled by false-positive heterogeneity in the same way as the Bayesian model. Its false-positive rate was biased by about the same amount (−0.08). Its coverage of the environmental effect was 0.76 under unstructured heterogeneity and 0.04 under structured confusion, within Monte Carlo error of the Bayesian model. Under unstructured heterogeneity, it covered the false-positive rate in 2% of replicates, against none for the Bayesian model.

### Do the remedies cost precision, and do the data reveal the need for them?

Including the occupancy covariate in the false-positive process did not decrease model coverage rates or increase CI width when false positives were homogeneous (see Table S1 for additional checks). The model including the occupancy covariate estimated the environmental association with 91–98% coverage across the nine homogeneous conditions, against 89–97% coverage for the constant-rate model, with intervals of nearly the same width (Appendix S1, Section S1.2).

Furthermore, under strong structured confusion, cross-validation preferred the model including the occupancy covariate by more than four units of ELPD in 94–100% of replicates, against at most 1% with homogeneous false positives. In contrast, the PPCs flagged the constant-rate model under both structured confusion and unstructured heterogeneity (Appendix S1, Section S1.5).

Letting the false-positive rate vary among sites at random, without any covariate, recovered more of the environmental effect under structured confusion than the practical fix did. In the four structured-confusion conditions, the site random-effect model covered the environmental effect in 73% and 87% of replicates at the lower false-positive rate (10% and 30% of sites verified), against 48% and 63% for the practical fix and 10% and 13% for the constant-rate model. At the higher rate, its coverage was 0.23 and 0.45, against 0.12 and 0.20 for the practical fix and 0.00 for the constant-rate model. Its bias of the environmental effect was +0.14 to +0.21 at the lower rate and +0.38 to +0.55 at the higher rate, against +0.22 to +0.28 and +0.52 to +0.62 for the practical fix. This gain came with wider intervals (mean width 0.62–0.72, against 0.54–0.62 for the practical fix and 0.50–0.53 for the constant-rate model) and slower mixing, as R̂ exceeded 1.01 in 1–25% of the fits even with twice as many iterations, although none had divergent transitions. Cross-validation preferred the site random-effect model to the constant-rate model by more than four units of ELPD in 399 of the 400 replicates, and to the practical fix in 34–39% of replicates at the lower rate and in 86–95% at the higher rate. The PPC flagged none of the site random-effect fits (Appendix S1, Section S1.3).

Under observation confirmation, the constant-rate correction removed 47–100% of the bias of a model that ignored false positives at cor(w, x) = 1.0. However, at the strongest confusion with cor(w, x) = 0.7, checking 30% of occasions raised its coverage only to 0.61 and 0.18 at the two false-positive rates. At cor(w, x) = 1.0, the model with the occupancy covariate in the false-positive process covered the environmental effect in 92–98% of replicates (Appendix S1, Section S1.1).

### Nightjar case study

In the nightjar data, changing the threshold from 0.2 to 0.8 altered the share of recordings counted as detections from 6.8% to 0.6%, and the mean false-positive rate per recording fell from 2.55% to 0.08% (Figure 7b). With thresholds of 0.4 to 0.8, the effects of temperature and relative humidity on nightly use were negative and close to one another. At 0.2, in contrast, the humidity effect weakened by about half and the temperature effect changed sign, to 0.17 (95% credible interval 0.05 to 0.29; Figure 7a). The fit at 0.2 also altered a parameter that should not be influenced by changes in the threshold: the intercept of the detection rate of the verified process, whose data are the same at every threshold. This intercept fell from −0.82 (−1.22 to −0.46) at 0.4 to −1.68 (−2.02 to −1.36). Thus, the model seems to have assigned part of the additional detections at the low threshold to nights it then considers as used. With all 1,199 verified recordings, the temperature effect at 0.2 was almost the same (0.16, 0.05 to 0.28), and so was the false-positive rate at every threshold. However, the detection rate of the verified process was more than twice as high, 0.54 to 0.74 across thresholds, against 0.16 to 0.32 with the random draw alone.

**Figure 7.**
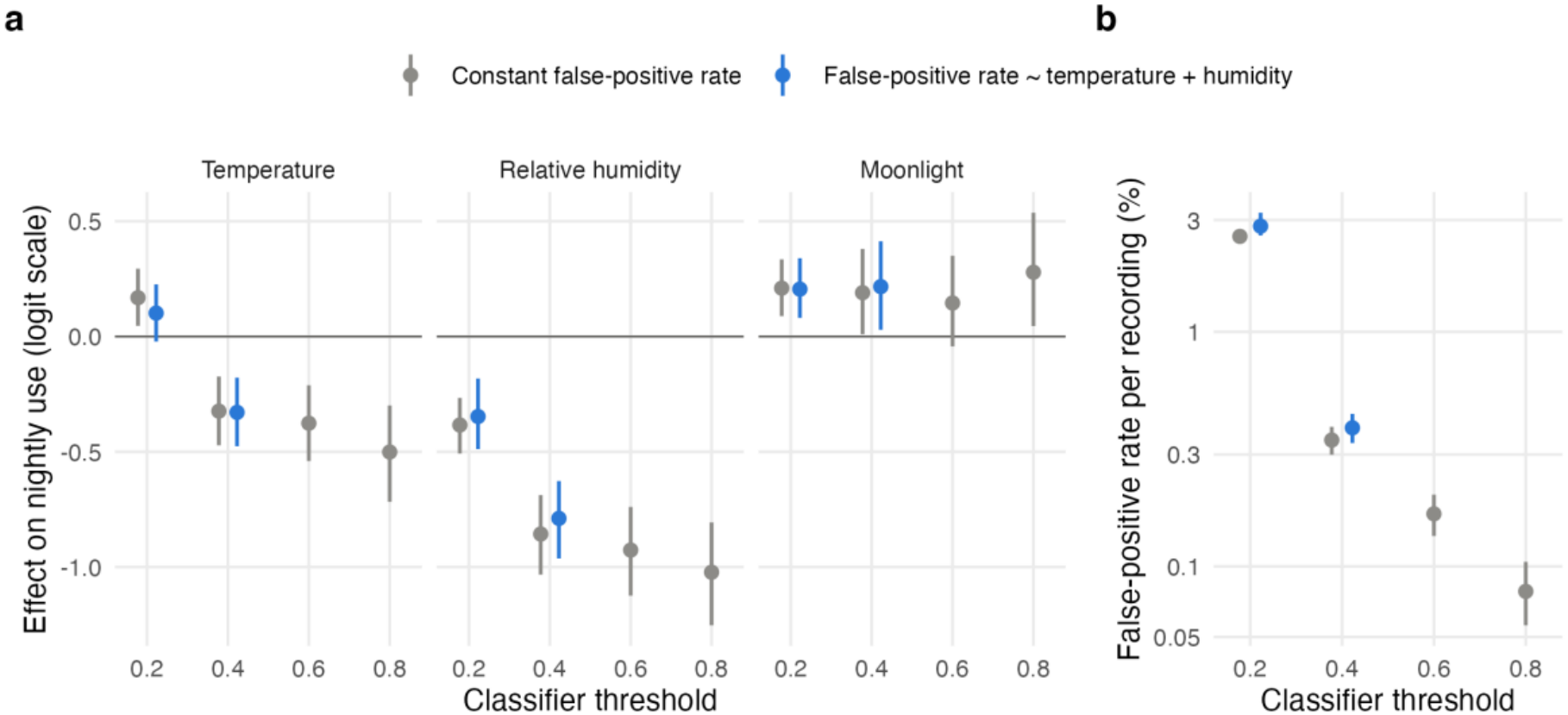
The nightjar data analysed at four classifier thresholds, with the random draw of recordings as verified data. (a) Posterior means and 95% CrI of the effects of temperature, relative humidity, and moonlight on nightly use, under a constant false-positive rate and with the false-positive rate modelled as a function of temperature and relative humidity (thresholds of 0.2 and 0.4 only). (b) Mean false-positive rate per recording, on a log scale. Notice that the weather effects are close to one another from 0.4 to 0.8, but at 0.2 the temperature effect changes sign, and the humidity effect weakens. Modelling the false-positive rate moves the temperature effect only part of the way back.

When the false-positive rate was modelled on temperature and relative humidity, false positives at the threshold of 0.2 rose with temperature (0.25 on the logit scale, 0.18 to 0.32). The temperature effect on nightly use shrank from 0.17 to 0.10, with an interval that now included zero. However, it did not return to the negative values found at a 0.4 threshold and above (Figure 7a). At 0.4, the false-positive rate fell with humidity (−0.38, −0.50 to −0.25). Even so, the occupancy effects on nightly use and the width of their intervals barely changed. Therefore, false positives that follow the temperature of the night seem to explain part, but not all, of the change at the low threshold. What remains may come from unmodelled variables or from changes in true detection, which these data cannot tell apart. Five of the six fits had *R̂* ≤ 1.01 and at most two divergent transitions. The fit with the false-positive rate modelled at 0.2 had 19 divergent transitions (0.5%) and R̂ up to 1.02 in the recorder variance and the detection parameters, but R̂ ≤ 1.01 for the parameters reported here. A repeat of this fit with a different number of parallel threads, which changes the path of the sampler, gave the same estimates to the second decimal (Appendix S1, Section S1.6).

### Sampling behaviour

The 4,300 fits of the main design had a single divergent transition, with the *R̂* ≤ 1.008. The 4,400 fits of the covariate-dependent block and of the intensity block had none, with *R̂* > 1.01 in only four fits (maximum 1.019). The diagnostics of all fits, including those of the additional checks and of the observation-confirmation design, are given in Appendix S1 (Section S1.6).

## Discussion

We found that, when false-positive rates are correlated with an environmental covariate of occupancy, false-positive occupancy models that assume a constant false-positive rate failed to correctly estimate the environmental association. The estimate of the environmental association was either biased toward zero or, at the higher false-positive rate, reversed in sign. The 95% interval of the environmental effect excluded the true value in most replicates. Verifying data from up to 90% of sites did not improve the model’s ability to estimate the environmental association. We also found that this failure would have been hard for a practitioner to notice, because the intervals did not widen. One possible explanation for this model behaviour is that a constant-rate model has no parameter through which the dependence of false positives on the covariate can be expressed as uncertainty. The information it misses would then be absorbed by the occupancy slope rather than by the width of its interval. The frequentist estimator `occuFP` behaved in the same way, indicating that the problem is not isolated to one implementation.

Our results add nuance to those of Clare et al. (2021), who found that, under the observation-confirmation design, the constant-rate correction reduced bias substantially even when the false-positive process was misspecified. Here, we find these models are robust only when the strength of the association between false-positive rate and the environmental covariate is low. When the association is weak, the constant-rate model kept calibrated intervals at every correlation we tested. This included false positives that depend on the occupancy covariate itself (e.g., Clare et al. 2021). The constant-rate model failed at stronger effects. Under observation confirmation, we reproduced the substantial reduction in bias that Clare et al. (2021) reported. Yet in the conditions where the correction removed 47–74% of the bias, its 95% interval contained the true value in at most 4% of replicates (Appendix S1, Section S1.1). A correction can therefore reduce bias substantially and still return intervals that cannot be trusted. The robustness of the constant-rate correction thus seems to hold for weak confusion and low false-positive rates, and to fail when strong confusion is combined with few checks. The different models and estimands of the two studies probably account for the rest of the divergence. Unfortunately, we cannot place the scenarios of Clare et al. (2021) on our intensity axis, because their parameterization differs from ours.

Modelling the false-positive process, rather than verifying more, is what improves the models’ ability to estimate the environmental association, and the relevance of the covariate used to model the process influences the level of improvement. We modelled the false-positive process with three types of covariates. First, given the exact confusing gradient, which a user may not be able to identify, the model recovered nominal coverage and the effect of the gradient on the false-positive rate. Second, given the occupancy covariate, which is correlated with the confusing gradient and which the user always has, the bias decreased by 34–62% under site confirmation. The observation-confirmation model recovered nominal coverage when false positives depended on that covariate itself. Unlike the constant-rate model, it also improved as verification increased. Third, given a proxy of the confusing gradient that was as strongly correlated with it as the occupancy covariate was, the model recovered less. This seems to follow from the fact that only the component of the gradient aligned with the occupancy covariate leaks into its slope. This remedy seems to cost little when false positives are in fact homogeneous, as the coverage and width of the intervals changed very little (Appendix S1, Section S1.2). Contrary to our expectation, a site random effect on the false-positive rate, which needs no covariate, recovered more than the occupancy covariate did under structured confusion, although its coverage stayed below the nominal level, especially at the higher false-positive rate. This seems to happen because, with 20 occasions per site, the detections at each site carry information on its own false-positive rate, so that the site effects absorb much of the structured variation, whereas shrinkage toward the mean leaves part of it in the environmental effect. With fewer occasions per site, the site effects will probably absorb less of this variation. However, this remedy should be compared with a site effect on true detection, which it can otherwise mistake for false positives (https://github.com/diogoprov/fpcalib; Supplementary Material). Finally, our test used a single occupancy covariate with 300 sites and 20 occasions per site. With several covariates and fewer sites, each additional term in the false-positive process will probably widen the intervals more.

The nightjar case study illustrates the same mechanism revealed by the simulation. When the classifier threshold was lowered, increasing the false-positive rate, the temperature effect on nightly use changed sign under a constant false-positive rate. Modelling the false-positive rate on the conditions of the night showed that false positives rose with temperature, although the temperature effect did not return to the negative values found at higher thresholds. False positives that follow the conditions of the night therefore seem to explain part, but not all, of the threshold dependence of the nightly use estimates reported by Piatti et al. (2026). At the threshold of 0.4, in contrast, the effects on nightly use and the width of their intervals were similar between models that did and did not model the false-positive rate. Thus, in this case, modelling the false-positive rate did not widen the intervals.

One limitation of the nightjar example is that its verified recordings were not all selected independently of the classifier. About a fifth of them, holding 214 of the 257 verified presences, were added after the random draw to increase the number of presences, and were chosen with BirdNET scores and probably after listening. This selection departs from the assumption of the site-confirmation design that verification is independent of the true state. It seems to have inflated the detection rate of the verified process, which was more than twice as high with all recordings as with the random draw alone. In contrast, the false-positive rate and the sign change of the temperature effect at the lowest threshold barely changed, so the mechanism we describe does not seem to depend on how the verified recordings were chosen. However, restricting the verified data to the random draw leaves only 43 presences, in 39 site-nights, to anchor the model. The example therefore also shows why clips to be verified should be drawn at random, with their inclusion probabilities recorded.

Taken together, our results suggest a workflow for surveys in which the confusing gradient is unknown in advance. First, the recordings to be verified as ground truth should be drawn at random, independently of the classifier output, with their inclusion probabilities recorded, as the R package `sheepdog` allows (*in review*). A stratified random sample, with the same number of recordings per site, keeps sites with more recordings or detections from dominating the verified data. Spreading the verified sites along the occupancy covariate and any suspected confusing gradient also ensures that the verified data cover the range over which the false-positive rate may change. The correction assumes that verification is independent of the classifier scores and of the true state, an assumption that the nightjar example partly violated. Second, the false-positive process should include the occupancy covariates and any measured correlate of the confusion, such as background noise or the activity of acoustically similar species. When no correlate of the confusion was measured, a site random effect on the false-positive rate is a candidate model that needs no covariate. Restricting the analysis to the hours in which the target species calls can also reduce false positives, as the acoustic community, and probably the false-positive rate, changes between day and night (Sugai et al. 2020). Third, competing models of the false-positive process can be compared by leave-one-out cross-validation (LOOCV), which in our simulations detected strong structured confusion. In contrast, the PPC revealed that the false-positive rate varies among sites, but not whether that variation tracks the occupancy covariate (Appendix S1, Section S1.5). Finally, neither check shows whether the preferred model still biases the environmental effect. The design itself should therefore be checked by simulation, which `crywolf` provides for a fitted model (`fp_calibrate_fit()`) and for alternative levels of verification (`fp_verification_curve()`). Such checks reveal structured confusion only if the simulated scenarios include it, so they should cover plausible gradients of confusion.

One important limitation of our study is that the simulations cover a single species in a single season, with site confirmation as the main design, observation confirmation at two correlations between the confusing gradient and the occupancy covariate, and a single combination of false-positive rate and verification in the intensity block. We also kept true detection constant across sites. Detection that varies among occupied sites also attenuated the environmental effect in simulations of the `crywolf` package (Supplementary Material). Its interaction with structured false positives remains to be explored. Additionally, we simulated structured confusion through a single latent gradient with a linear effect on the logit of the false-positive rate. However, real sources of confusion may act at the level of occasions, through noise or the calling activity of other species. Accordingly, our results should be taken as a demonstration of the mechanism and of its order of magnitude. Further studies should test it in multispecies designs in which the confusing species is itself modelled.

In summary, we have shown that verification does not protect inference on environmental relationships when false positives strongly track the occupancy gradient, and that modelling the false-positive process with covariates is a more effective remedy than verifying more under a constant rate. Future studies should combine score-based observation models (Rhinehart et al. 2022, Ogawa et al. 2025) with covariate-dependent false-positive rates, to ask whether the classifier scores carry enough information to identify the dependence that verification alone cannot.

## AI use disclosure

Following the AIdIT framework for reporting AI use (Drobniak et al. 2026), the COPE position on AI and authorship (COPE 2023), and the Wiley generative-AI guidelines, we disclose the following.

### Was AI used? Yes. What was used?

Large language models of the Claude family (Anthropic; claude-opus-4-8, claude-opus-5, and claude-opus-5-5) were during the preparation of this simulation study and manuscript, from August to December 2026.

### How was it used?

The AI-assisted tasks, mapped onto the AIdIT taxonomy of research-cycle stages and areas of use, were the following.

| **Research cycle stage** | **AI-assisted tasks (AIdIT area of use)** |
|---|---|
| Conceptualisation | Gap identification and literature review, situating the work against Miller et al. (2011), Chambert et al. (2015), Stolen et al. (2019) and Clare et al. (2021) (content comparisons) |
| Formal analysis | Statistical model formulation and new code generation; refining existing code; comparing the Bayesian and frequentist implementations; launching and monitoring the simulation runs on local and cloud computers (content generation, refinement, comparisons) |
| Methods | Proposing the simulation design: the three false-positive regimes, the near-zero-rate condition, and the verification sweep (content generation) |
| Validation | Diagnosing sampling behaviour and error management; cross-checking the model against the published multiple-methods code; writing a reproduction document that recomputes every number in the text from the stored results (content refinement, comparisons) |
| Visualisation | Code generation for the figures and the model DAG; refinement of figure aesthetics (content generation, refinement) |
| Writing | Drafting the Methods and Results text; revising the text in response to the coauthors’ comments; bibliography assembly and language editing; identifying literature to cite (content generation, refinement) |

### Compliance and human oversight

The authors directed all AI-assisted work, decided which analyses were run, and reviewed, corrected, and approved every output. All statistical results and figures were checked against the model output, and every citation and its content was verified against the primary source, with no reference accepted on the model’s word. The authors take full responsibility for the entire content of the paper (COPE 2023), including the AI-assisted parts.

### Reproducibility

The AI-assisted code, comprising the Stan model, the simulation and scoring functions, and the figure scripts, is openly archived in the repository and was reviewed by the authors. A log of the AI-assisted tasks, with the decision and verification of the authors for each, is archived in the repository (AI_INTERACTION_LOG.md), and the transcripts of the AI sessions are available from the corresponding author upon request.

### Additional comments

AI was used as an assistant for coding, figure production, literature review, and language. The conception of the study, the interpretation of the results, and all scientific claims are the authors’ own.

### Data and code availability

All data and code needed to reproduce the analyses and figures are openly available in a research compendium at https://github.com/diogoprov/fpcalib. The compendium holds the Stan model, the simulation and scoring functions written for `cmdstanr` (Gabry and Češnovar 2023) and `unmarked` (Fiske and Chandler 2011), the scripts that regenerate every figure, and the scored simulation outputs, so that the figures reproduce without the multi-hour rerun. The published multiple-methods code of Miller et al. (2011) and Chambert et al. (2015), against which we verified our implementation, remains available from those sources. The version that reproduces the results reported here, 0.5.0, is archived in Zenodo (https://doi.org/10.5281/zenodo.25107066).

## Acknowledgements

DBP receives a fellowship from the Fundação de Apoio para o Desenvolvimento do Ensino, Ciência e Tecnologia do Mato Grosso do Sul (FUNDECT, #83/027.032/2024). Data for the nightjar used in the analysis was collected with the support of a project from FUNDECT (# 95/2023) to LP.

## Author contributions

Diogo B. Provete: Conceptualization (Lead); Methodology; Software (Lead); Formal analysis (Lead); Investigation; Data curation; Visualization (Lead); Writing – original draft (Lead); Writing – review & editing (Equal). Tessa Rhinehart: Methodology; Writing – review & editing (Equal). Liliana Piatti: Investigation; Data curation (Lead); Funding; Project administration (Equal); Resources (Lead); Writing – review & editing (Equal). Larissa S. M. Sugai: Methodology; Project administration (Equal); Writing – review & editing (Equal).

## References cited

Amundson, C. L., Royle, J. A. and Handel, C. M. 2014. A hierarchical model combining distance sampling and time removal to estimate detection probability during avian point counts. The Auk 131: 476–494.

COPE (Committee on Publication Ethics). 2023. Authorship and AI tools. https://publicationethics.org/news-opinion/artificial-intelligence-and-authorship

Carpenter, B., et al. 2017. Stan: a probabilistic programming language. Journal of Statistical Software 76(1):1–32.

Chambert, T., D. A. W. Miller, and J. D. Nichols. 2015. Modeling false positive detections in species occurrence data under different study designs. Ecology 96:332–339. doi:10.1890/14-1507.1

Chambert, T., J. H. Waddle, D. A. W. Miller, S. C. Walls, and J. D. Nichols. 2018. A new framework for analysing automated acoustic species detection data: occupancy estimation and optimization of recordings post-processing. Methods in Ecology and Evolution 9:560–570. doi:10.1111/2041-210X.12910

Clare, J. D. J., P. A. Townsend, and B. Zuckerberg. 2021. Generalized model-based solutions to false-positive error in species detection/nondetection data. Ecology 102(2):e03241. doi:10.1002/ecy.3241

Clement, M. J., T. J. Rodhouse, P. C. Ormsbee, J. M. Szewczak, and J. D. Nichols. 2014. Accounting for false-positive acoustic detections of bats using occupancy models. Journal of Applied Ecology 51:1460–1467. doi:10.1111/1365-2664.12303

Clement, M. J., J. A. Royle, and R. J. Mixan. 2022. Estimating occupancy from autonomous recording unit data in the presence of misclassifications and detection heterogeneity. Methods in Ecology and Evolution 13:1719–1729. doi:10.1111/2041-210X.13895

Drobniak, S. M., et al. 2026. A systematic map of generative AI guidelines and reporting in ecology and evolutionary biology: towards the framework of AI disclosure for Improved Transparency (AIdIT). Research Integrity and Peer Review. doi:10.1186/s41073-026-00230-1

Ferguson, P. F. B., M. J. Conroy, and J. Hepinstall-Cymerman. 2015. Occupancy models for data with false positive and false negative errors and heterogeneity across sites and surveys. Methods in Ecology and Evolution 6:1395–1406. doi:10.1111/2041-210X.12442

Fiske, I., and R. Chandler. 2011. unmarked: an R package for fitting hierarchical models of wildlife occurrence and abundance. Journal of Statistical Software 43(10):1–23.

Funosas, D., L. Barbaro, L. Schillé, A. Elger, B. Castagneyrol, and M. Cauchoix. 2024. Assessing the potential of BirdNET to infer European bird communities from large-scale ecoacoustic data. Ecological Indicators 164:112146. doi:10.1016/j.ecolind.2024.112146

Gabry, J., and R. Češnovar. 2023. cmdstanr: R interface to CmdStan.

Gibb, R., E. Browning, P. Glover-Kapfer, and K. E. Jones. 2019. Emerging opportunities and challenges for passive acoustics in ecological assessment and monitoring. Methods in Ecology and Evolution 10:169–185. doi:10.1111/2041-210X.13101

Kahl, S., C. M. Wood, M. Eibl, and H. Klinck. 2021. BirdNET: a deep learning solution for avian diversity monitoring. Ecological Informatics 61:101236. doi:10.1016/j.ecoinf.2021.101236

Knight, E. C., K. C. Hannah, G. J. Foley, C. D. Scott, R. M. Brigham, and E. Bayne. 2017. Recommendations for acoustic recognizer performance assessment with application to five common automated signal recognition programs. Avian Conservation and Ecology 12:14. doi:10.5751/ACE-01114-120214

Luijken, K., A. Lohmann, U. Alter, J. Claramunt Gonzalez, F. J. Clouth, J. L. Fossum, L. Hesen, A. H. J. Huizing, J. Ketelaar, A. K. Montoya, L. Nab, R. C. C. Nijman, B. B. L. Penning de Vries, T. D. Tibbe, Y. A. Wang, and R. H. H. Groenwold. 2024. Replicability of simulation studies for the investigation of statistical methods: the RepliSims project. Royal Society Open Science 11:231003. doi:10.1098/rsos.231003

MacKenzie, D. I., J. D. Nichols, G. B. Lachman, S. Droege, J. A. Royle, and C. A. Langtimm. 2002. Estimating site occupancy rates when detection probabilities are less than one. Ecology 83:2248–2255. doi:10.1890/0012-9658(2002)083[2248:ESORWD]2.0.CO;2

Martins, F. C., P. Segurado, and J. T. Marques. 2025. Acoustic detection and occupancy models: a systematic review with insights for future monitoring programs. Ecological Indicators 179:114081. doi:10.1016/j.ecolind.2025.114081

Miller, D. A. W., et al. 2011. Improving occupancy estimation when two types of observational error occur: non-detection and species misidentification. Ecology 92:1422–1428. doi:10.1890/10-1396.1

Morris, T. P., I. R. White, and M. J. Crowther. 2019. Using simulation studies to evaluate statistical methods. Statistics in Medicine 38:2074–2102. doi:10.1002/sim.8086

Nichols, J. D., Bailey, L. L., O’Connell, A. F., Talancy, N. W., Campbell Grant, E. H., Gilbert, A. T., Annand, E. M., Husband, T. P. and Hines, J. E. 2008. Multi-scale occupancy estimation and modelling using multiple detection methods. Journal of Applied Ecology 45: 1321–1329.

Ogawa, R., F. Gosselin, K. F. Darras, S. Roilo, and A. F. Cord. 2025. A classification-occupancy model based on automatically identified species data. Ecology 106(5). doi:10.1002/ecy.70086

Petry, P., J. Carruthers-Jones, C. Desjonquères, M. L. Nesenhöner, and C. M. Raymond. 2026. Framework for consistent BirdNET detection labelling to prevent biases in downstream community predictions. Ecological Indicators 185:114794. doi:10.1016/j.ecolind.2026.114794

Piatti, L., D. L. H. de Sousa, B. S. Oliveira, A. V. de Melo, L. S. M. Sugai, and D. B. Provete. 2026. Methodological choices influence ecological inference in passive acoustic monitoring of a Neotropical nightjar. Journal of Avian Biology, in press.

Rhinehart, T. A., D. Turek, and J. Kitzes. 2022. A continuous-score occupancy model that incorporates uncertain machine learning output from autonomous biodiversity surveys. Methods in Ecology and Evolution 13:1778–1789. doi:10.1111/2041-210X.13905

Royle, J. A., and W. A. Link. 2006. Generalized site occupancy models allowing for false positive and false negative errors. Ecology 87:835–841.

Sivula, T., M. Magnusson, A. A. Matamoros, and A. Vehtari. 2025. Uncertainty in Bayesian leave-one-out cross-validation based model comparison. Bayesian Analysis, advance online publication. doi:10.1214/25-BA1569

Stolen, E. D., et al. 2019. Accounting for heterogeneity in false-positive detection rate in southeastern beach mouse habitat occupancy models. Ecosphere 10(10):e02893. doi:10.1002/ecs2.2893

Sugai, L. S. M., T. S. F. Silva, J. W. Ribeiro, and D. Llusia. 2019. Terrestrial passive acoustic monitoring: review and perspectives. BioScience 69:15–25. doi:10.1093/biosci/biy147

Sugai, L.S.M., Desjonquères, C., Silva, T.S.F. and Llusia, D. (2020), A roadmap for survey designs in terrestrial acoustic monitoring. Remote Sens Ecol Conserv, 6: 220-235. 10.1002/rse2.131

R Core Team. 2024. R: A language and environment for statistical computing. version 4.6.1 Wiley. Best practice guidelines on research integrity and publishing ethics: generative AI. https://www.wiley.com/en-us/publish/article/ai-guidelines/

Williams, C., Y. Yang, M. Lagisz, K. Morrison, L. Ricolfi, D. I. Warton, and S. Nakagawa. 2024. Transparent reporting items for simulation studies evaluating statistical methods: foundations for reproducibility and reliability. Methods in Ecology and Evolution 15:1926– 1939. doi:10.1111/2041-210X.14415

Wood, C. M., and S. Kahl. 2024. Guidelines for appropriate use of BirdNET scores and other detector outputs. Journal of Ornithology 165:777–782. doi:10.1007/s10336-024-02144-5

